# Combining 3D photogrammetry and image-based annotation to assess habitat types and megabenthos in a sediment pond at the Reykjanes Ridge (North Atlantic)

**DOI:** 10.64898/2026.12.16.774553

**Authors:** Patrik Beggel, Christina Nadolsky, Ulrike Hanz, Tanja Stratmann

## Abstract

On young mid-ocean ridge flanks, faulting creates abyssal hills separated by sediment ponds, so sediment and exposed rock alternate over short distances. Yet how this mosaic structures deep-sea megafauna has rarely been quantified in three dimensions. Here, 1.2 ha of seafloor in “Squid Pond”, a sediment pond on the Mid-Atlantic Ridge, between 1,454 and 1,655 m water depth was reconstructed from archived remotely operated vehicle video by structure-from-motion photogrammetry. In the 3D models, 5,984 megafaunal individuals of 67 morphotypes were localized in five habitats: soft sediment, boulders, rocky outcrops, coral rubble, and basalt walls. Basalt walls held 30% of individuals on only 8% of the area. Suspension feeders made up 97% of individuals, and deposit feeders were nearly absent even on soft sediment, suggesting that food arrives mainly in suspension. Assemblages also varied within habitats across the pond, most strongly on soft sediment, pointing to smaller-scale drivers. Small patches often consisted of a single morphotype, consistent with recruitment near conspecifics. No habitat held more than 79% of all morphotypes, so full diversity depends on the whole mosaic. This first quantitative description provides a baseline for coral and sponge assemblages, indicators of vulnerable marine ecosystems.

## Introduction

The deep sea is not the barren, homogeneous environment it was long thought to be. Although much of the deep seafloor is characterized by low temperatures, perpetual darkness and limited food supply, it encompasses a wide range of geological and oceanographic settings, from abyssal plains to mid-ocean ridges, seamounts and submarine canyons [1,2]. Within these settings, deep-sea ecosystems can sustain high benthic biomass and biodiversity [1,3]. This requires a sufficient supply of food and the availability of suitable substrate. Elevated topographic features such as mid-ocean ridges and seamounts reduce the distance over which surface-derived organic matter sinks to the seafloor and thereby enhance the flux of particulate organic carbon (POC) to benthic communities [4,5]. Their interaction with currents can further intensify near-bottom flow and turbulent mixing, increasing the delivery of food particles to suspension feeders [6,7]. At the same time, these features expose hard substrate such as volcanic rock, which many sessile suspension feeders require for settlement [4,8].

Many of these sessile suspension feeders are habitat-forming ecosystem engineers. In particular, cold-water corals (CWC) and sponges can develop dense aggregations, forming cold-water coral reefs and sponge grounds [9,10]. Their three-dimensional (3D) growth increases surface area and spatial complexity of the ecosystem. This can enhance local biodiversity by providing nursery, shelter and foraging habitat for many associated species, including commercially important fish [10–12]. As CWC and sponges are structurally complex, fragile and slow to recover from disturbance, these taxa are recognized as indicators of vulnerable marine ecosystems (VMEs) [13]. These are threatened in particular by deep-water demersal fisheries that target ridges and seamounts [8,14].

Several studies have related megafauna to substrate at the Mid-Atlantic Ridge (MAR). For instance, diversity is higher on bedrock and boulders than on sediment [15], the number of coral taxa increases with hard-substrate cover [16], and species richness on steep slopes peaked at intermediate rock cover [8]. The effect of substrate on density is less clear. Coral abundance increased with hard-substrate cover at shallower MAR sites [16], and off Nova Scotia [17], whereas neither assemblage composition nor the abundance of major taxa correlated with hard-substrate availability at 2,100–2,600 m depth [8]. Bedrock may also remain largely uncolonized, possibly where current exposure limits the supply of suspended food [8,15]. These studies compared sites up to several hundred kilometers apart [8,18] or across more than 2,000 m of depth [15]. At such scales, substrate effects are difficult to separate from differences in depth, current regime and food supply [19]. At mid-ocean ridges, volcanic and sedimentary processes create much finer-scaled mosaics, for example in sediment ponds bounded by abyssal hills.

One such setting was surveyed in 2022 during the RV Meteor expedition M183 to the southern Reykjanes Ridge. This ridge is slow-spreading (full spreading rate of 22 mm yr^−1^) [20] and extends approximately 900 km from southwest Iceland to the Bight Fracture Zone at 56.5° N in the North Atlantic (Fig. 1). Near the axis, the seafloor consists of alternating ridges and troughs [21], where the interaction between bottom currents and this rough topography strongly controls sedimentation: sandy sediments occur mainly on exposed highs, whereas clay-dominated sediments accumulate in depressions known as sediment ponds [22,23]. At water depths of 1,600–1,900 m near the southern spreading axis, the dominant water masses are Icelandic Slope Water and Labrador Sea Water [24].

**Figure 1.**
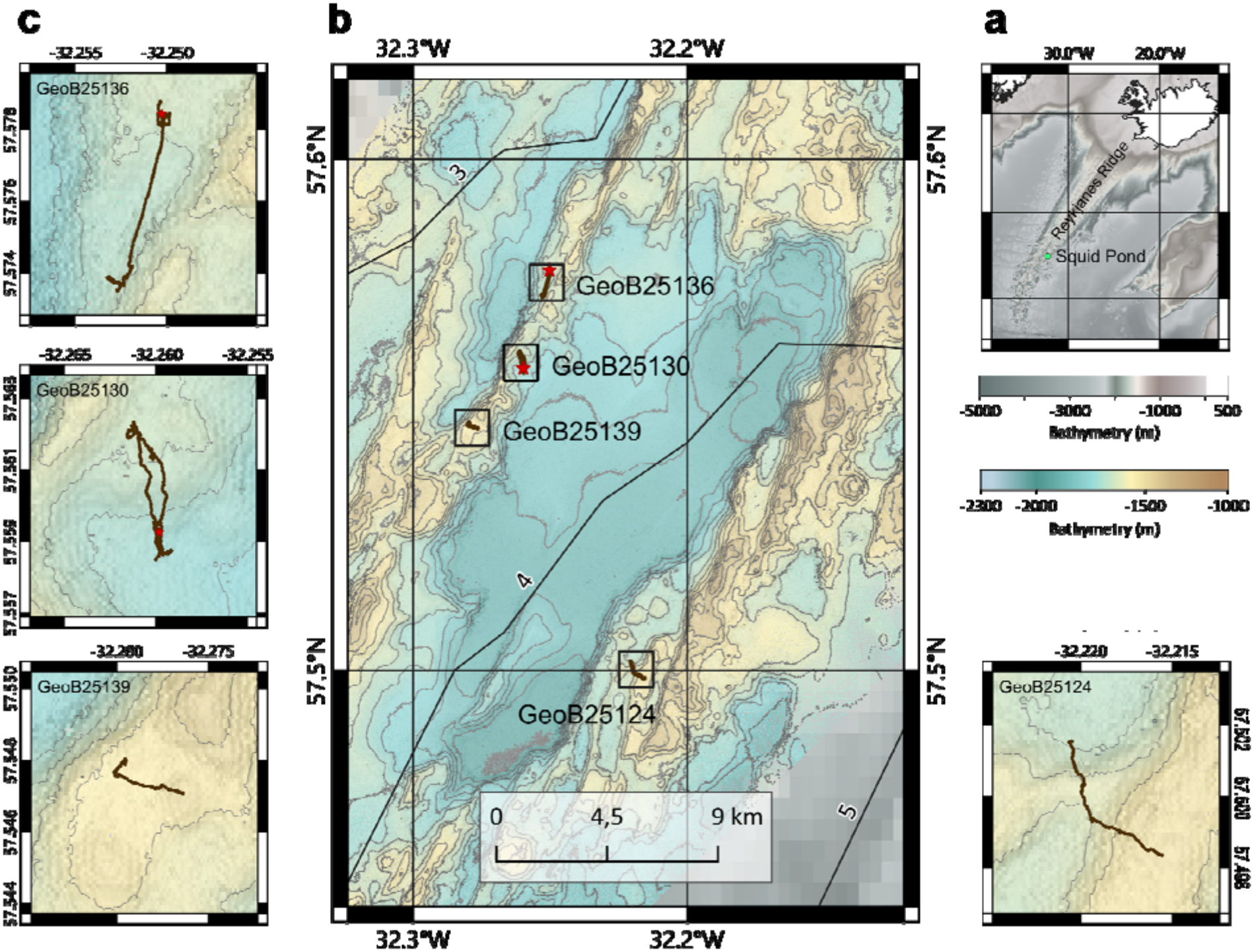
(a) Bathymetric map of the Reykjanes Ridge, North Atlantic Ocean [27] on a 15 arc-second interval grid (≈ 230 × 460 m at this latitude) shown in an undersaturated color shading. (b) Bathymetric map of Squid Pond based on 10 × 10 m high-resolution data from Bach et al. [26]. Crustal isochrones from Seton et al. [25] are shown as dashed lines. Stations – representing the remotely operated vehicle (ROV) dives and, if present, the respective push core locations – are shown as lines and red stars. (c) Detailed view of each dive. All maps were created using QGIS [28] in the WGS 84 / Pseudo-Mercator (EPSG:3857) coordinate system.

A 6 × 14 km sediment pond called “Squid Pond” is located on the eastern Reykjanes Ridge flank (57.60°–57.45° N, 32.12°–32.32° W) with water depths of ∼1,900 m, bounded by basaltic abyssal hills with crests at ∼1,200 m depth. The underlying oceanic crust below this pond is estimated to be 3.5 Myr old in the west and 4.5 Myr old in the east [25], and hydrothermal circulation through the crust has been reported [26]. The pond area combines flat sediment and exposed basaltic rock, from scattered boulders to steep walls, within short distances.

The rugged terrain of the abyssal hills bounding the sediment pond complicates faunal quantification. Traditionally, the area surveyed by seabed imagery is estimated as a planar (two-dimensional) projection from downward-facing or oblique images [15,29]. Such projections smooth rugged topography and miss surfaces beneath overhangs, and thus can underestimate the surface available to fauna [29,30]. Densities related to this projected area are consequently overestimated. Structure-from-motion (SfM) photogrammetry overcomes this limitation by reconstructing the seafloor in 3D from overlapping images [30–32]. The resulting models resolve surface area, slope and fine-scale structural complexity, so that habitat extent and faunal densities can be related to the actual seafloor surface. Such reconstructions can also be built from archived remotely operated vehicle (ROV) video and sensor data that were not recorded for photogrammetric purposes [31,33]. Existing datasets can therefore be used for quantitative ecological studies without additional ship time.

This study provides the first quantitative description of benthic megafauna at Squid Pond. The archived M183 video was analyzed by combining traditional photo annotation with SfM photogrammetry to measure megafaunal densities and map faunal distribution across habitats. The analysis was restricted to four ROV dives that provided the navigation data required to scale the photogrammetric models. The following research questions were addressed: (1) Which habitats occur at Squid Pond, how much area do they cover, and how do they differ in slope and rugosity? (2) How do megafaunal density, diversity and composition differ among habitats and stations? (3) Does the functional composition of the megafauna reflect environmental differences between habitats?

## Results

### Environmental conditions

Water samples from four CTD casts in the pond basin at ∼1,600 m depth, within the depth range of the ROV dives, were nearly uniform [34] (Table S1). Temperatures ranged from 3.67 to 3.74°C, the salinity was 34.96, and oxygen concentrations were between 252.0 and 253.3 µmol kg^⁻^¹ (79.4–79.9% saturation). Nutrient concentrations were 16.4– 16.6 µmol L^⁻^¹ for nitrate, 1.04–1.07 µmol L^⁻^¹ for phosphate, and 10.5–12.2 µmol L^⁻^¹ for silicate, while nitrite was negligible (≤ 0.008 µmol L^⁻^¹). Total alkalinity ranged from 2,295 to 2,298 µmol kg^⁻^¹, dissolved inorganic carbon (DIC) from 2,138 to 2,158 µmol kg^⁻^¹, and pH on the total scale was between 7.96 and 8.01.

Surface sediments had a total organic carbon (TOC) content of 0.38 wt.% in core GeoB25130-6 and 0.23 wt.% in core GeoB25136-8 (Fig. S1). In both cores, TOC content decreased by ∼40% within the uppermost 20–22 cm.

### Habitat composition and topography

The reconstructed seafloor (11,799 ± 1,770 m²) comprised five habitat types (Fig. 2). These were flat, unconsolidated soft sediment (SS), isolated hard substrate (IH) of individual boulders, consolidated rocky outcrops (RO), fragmented coral rubble (CR), and steep to vertical basalt walls (BW; details in the supplementary material). Soft sediment (49.6**%**) and RO (32.7**%**) covered most of the area and occurred at all four stations. Coral rubble (8.8%) occurred only at GeoB25124, and BW (7.9%) only at GeoB25124 and GeoB25139. Isolated hard substrate formed the smallest fraction (0.9%), with 38 scattered boulders within SS at all four stations. Habitat composition consequently differed among stations (Fig. 3; Table S2).

**Figure 2.**
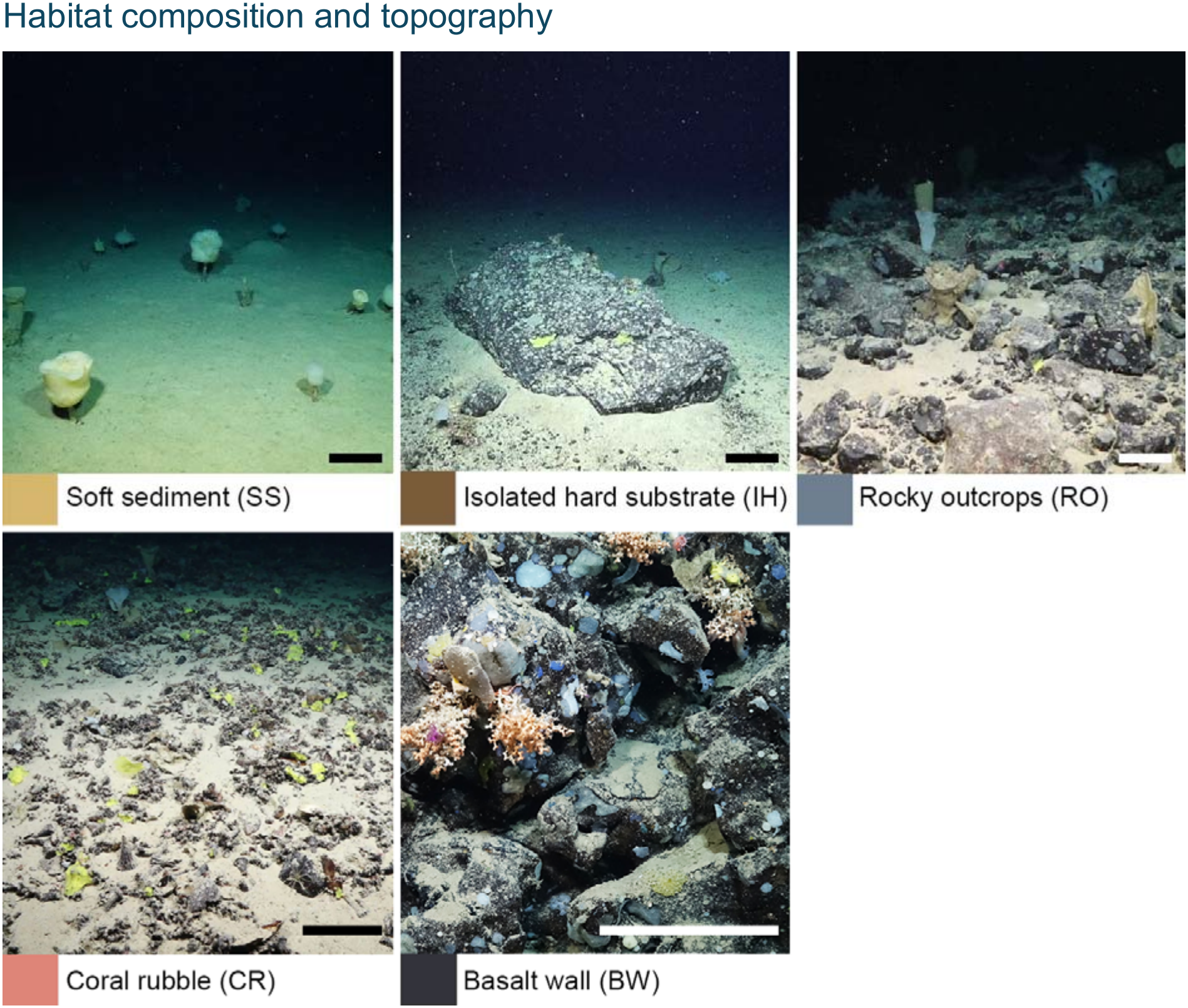
Representative images of the five habitat types that were present at Squid Pond. Scale bar represents 20 cm.

**Figure 3.**
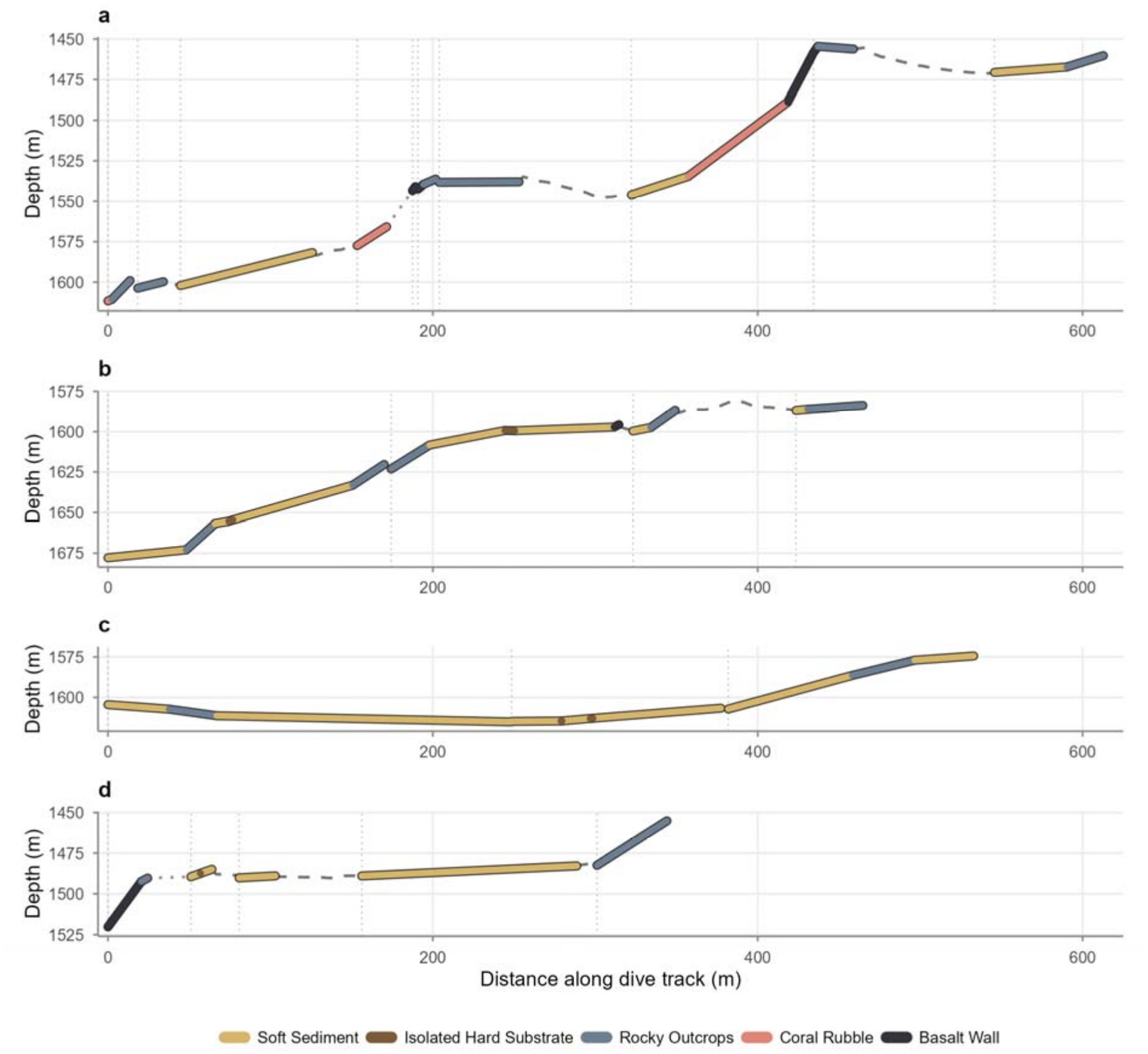
Bathymetric profile of the four stations (a) GeoB25124, (b) GeoB25130, (c) GeoB25136 and (d) GeoB25139 with habitat classification. Dotted lines indicate areas that could not be reconstructed.

For habitat comparisons, each habitat within a reconstructed segment served as one replicate (n = 47; SS 14, IH 10, RO 14, CR 4, BW 5). Slope and surface rugosity, derived from the 3D meshes, were lowest in SS and highest in BW (Table S3). Slopes were lowest on SS (16.2 ± 7.0°), intermediate on CR (28.9 ± 10.7°), RO (36.1 ± 10.6°), and IH (37.5 ± 9.8°), and highest on BW (59.0 ± 4.4°). On average, 75 ± 9% of the BW area was steeper than 45°, compared with 3% on SS. In comparison, the calculated critical slope for the semidiurnal (M2) internal tide was 7.2°.

Rugosity, the full-resolution 3D surface area relative to a mesh decimated to 0.25 m, was lowest on SS and CR (1.06 ± 0.04 and 1.07 ± 0.05), intermediate on RO (1.09 ± 0.04) and IH (1.13 ± 0.07), and highest on BW (1.17 ± 0.04). In total, small-scale relief added 4.6% to the surface area of SS and 16.6% to that of BW (Table S3).

### Megafauna assemblage

#### Megafauna inventory

In total, 6,587 megafauna annotations were made in 999 frames (e.g., Fig. 4). Of the 74 morphotypes, 73 belonged to eight phyla, mostly Porifera (36), Cnidaria (15), and Echinodermata (11); one morphotype remained unidentified (Fig. S2; Table S4). Excluding spatial duplicates from overlapping frames (n = 448), annotations that could not be localized on the mesh (n = 114) or assigned to a habitat (n = 32), and fish (n = 9) left 5,984 individuals for quantitative analyses (Table S5). These belonged to 67 morphotypes (excluding fish and the two encrusting sponges morphotype ‘white’ and morphotype ‘grey’ recorded as presence only, see below), and the Chao1 estimator predicted less than one more (67.8). Sponges made up 73% of all individuals (57–83% per habitat; Fig. 5c), cnidarians 16%, and echinoderms 10%. The five most abundant morphotypes comprised the encrusting sponge Demospongiae order indet. morphotype ‘yellow’ (27.5%), Caryophylliidae gen. indet. (12.1%), Hexactinellida order indet. 1 (9.4%), *Psolus* sp. inc. (6.4%), and *Tretopleura* sp. inc. (5.8%), and made up 61% of all individuals. In contrast, 24 morphotypes had fewer than ten individuals each. No habitat held more than 53 of the 67 morphotypes (79%, RO).

**Figure 4.**
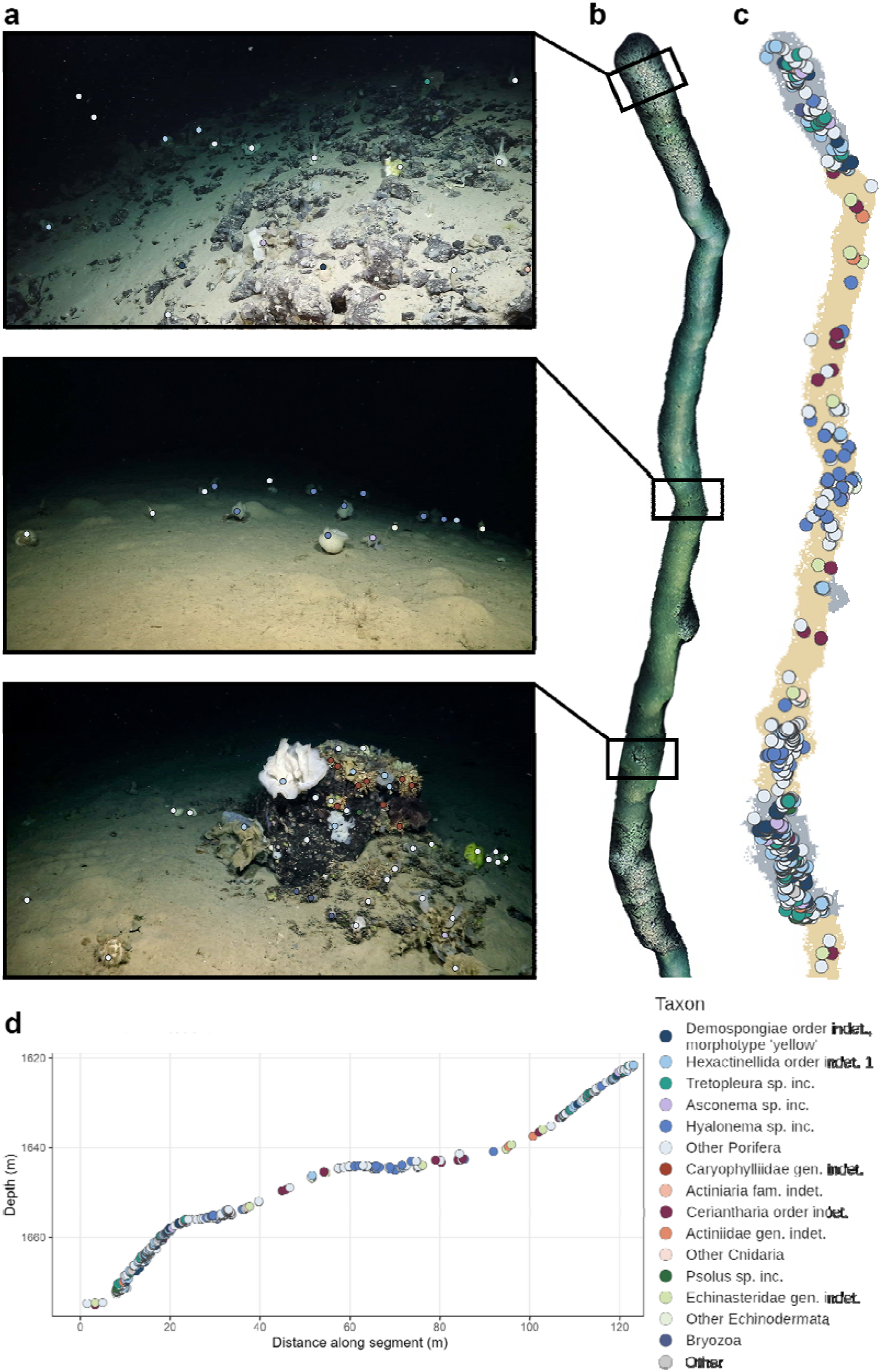
Part of the reconstructed segment B1 (station GeoB25130) as an example to illustrate the spatial relationship between habitat distribution and megafaunal assemblages. (a) Video frames from three positions along the segment. Colored dots mark annotated individuals. (b) Textured 3D mesh reconstruction of the same segment, providing photorealistic context. Boxes mark the positions of the frames in (a). (c) Top-down orthographic map showing SS (beige), RO (gray), and the 3D-localized positions of annotated megafauna (486 individuals). (d) Depth profile of annotated megafauna along the segment. In (a), (c), and (d), colors indicate taxa.

**Figure 5.**
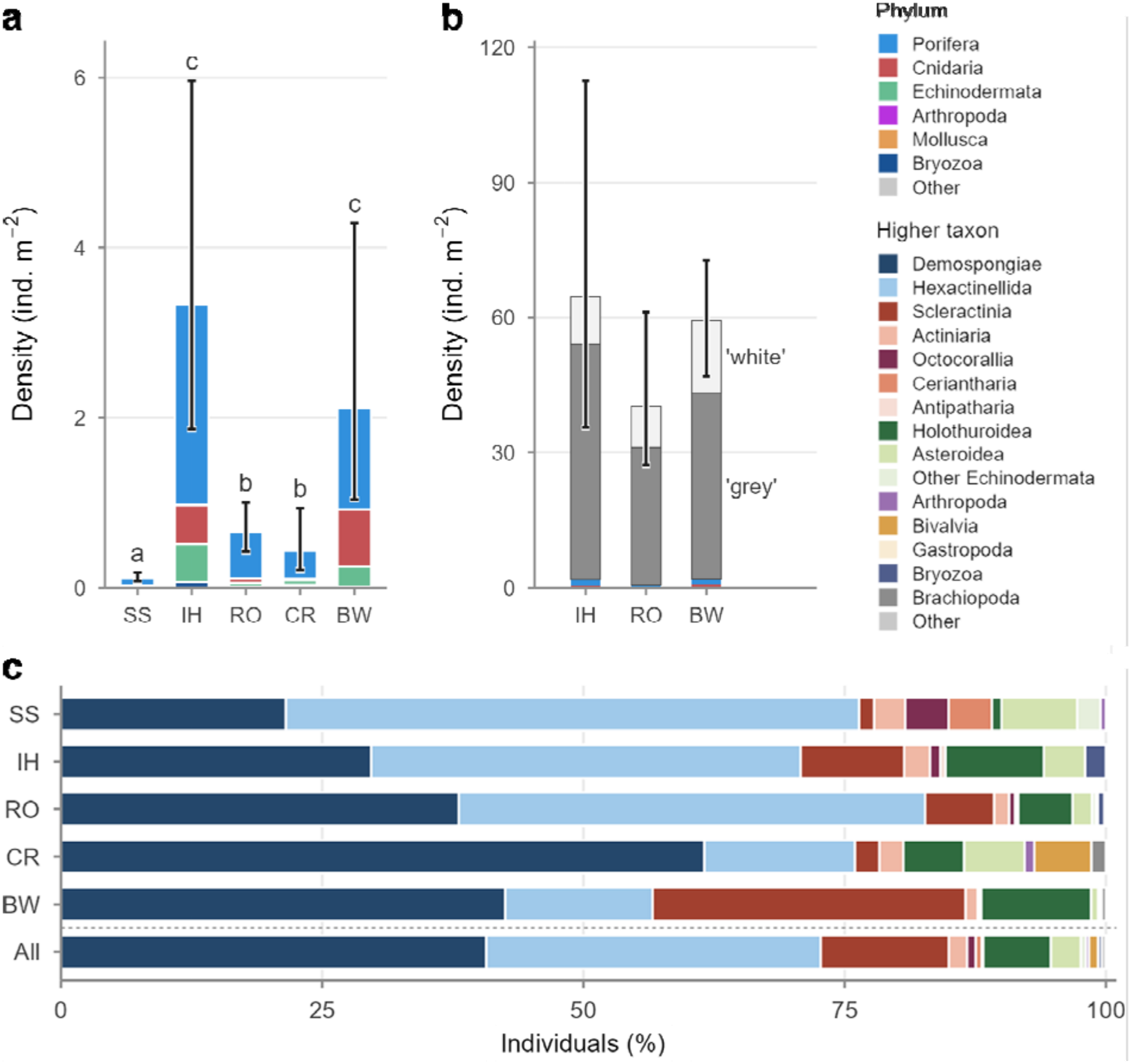
(a) Megafauna density per habitat. Bars show estimates from the negative binomial GLMM; habitats sharing a letter do not differ significantly in density (Tukey post hoc test). Bar segments represent the observed share of each phylum. (b) Pooled density on IH, RO, and BW with the encrusting sponges ‘grey’ and ‘white’ added at their density in the benchmark sections (upper bar segments). (c) Composition of individuals per habitat and for all habitats pooled by higher taxon (class, order for Cnidaria). Error bars show 95% intervals, from the GLMM in (a) and from bootstrapping over the benchmark sections in (b). Encrusting sponges recorded as presence only (‘grey’ and ‘white’) are not included in (a) and (c).

#### Megafauna densities

Megafaunal density averaged 0.51 ind. m^⁻^² (95% CI 0.29–0.83) and differed strongly among habitats (GLMM, n = 47 units, χ² = 61.9, df = 4, p < 0.001; Table S6), but not with depth (p = 0.39). Density was highest on IH (3.33 ind. m^⁻^², 1.86–5.96) and BW (2.11 ind. m^⁻^², 1.04–4.29), about 29 and 19 times that on SS (0.11 ind. m^⁻^², 0.07–0.18). Values were intermediate on RO (0.65 ind. m^⁻^²) and CR (0.44 ind. m^⁻^²), which formed a middle group between SS and the pair IH and BW (Tukey, p < 0.05; Fig. 5a). Consequently, BW held 30% of all individuals on 8% of the surveyed area, whereas SS held 13% on 50%.

Of the four encrusting sponge morphotypes, ‘blue’ (182 individuals) and ‘yellow’ (1,645 ind.) were counted, whereas ‘grey’ and ‘white’ formed dense, often confluent patches and were recorded only as present or absent per frame. They occurred in 22% of all frames, mostly on BW (94%) and RO (46%), and rarely on CR (13%) and SS (3%). Complete counts of ‘grey’ and ‘white’ in 17 benchmark sections (39.9 m² in total; Fig. S3) on IH, RO, and BW yielded 43.8 ind. m^⁻^² (95% CI 34.9–55.7 ind. m^⁻^²), with no difference among habitats (NB-GLM, likelihood-ratio test: χ² = 1.06, df = 2, p = 0.59; Table S7). Their habitat-specific densities were 40 (IH), 88 (RO), and 50 (BW) times the density of all other megafauna on the same area. Extrapolated to entire habitats, ‘grey’ and ‘white’ would make up 97–99% of all individuals on IH, RO, and BW (Table S7).

#### Megafauna diversity

Diversity was highest on SS, intermediate on IH and RO, and markedly lower on CR and BW (Fig. 6a, b; Table S8). At a common sample coverage of 96%, morphotype richness (Hill number of order q = 0) ranged from 21.2 on CR and 22.1 on BW to 37.8 on SS. Shannon diversity (q = 1), a metric more sensitive to evenness, was 17.3 (95% CI 15.7– 18.9) on SS, 16.1 (13.4–18.8) on IH, and 14.8 (14.0–15.6) on RO. It was lowest on CR, 6.0 (5.3–6.8), and BW, 7.4 (6.9–7.9), both dominated by few morphotypes. Richness still increased with sample size on IH, CR, and BW, where Chao1 indicated that 81%, 74%, and 85% of morphotypes had been recorded (Fig. S4; Table S8). Including ‘grey’ and ‘white’ at their benchmark densities would add two morphotypes to IH, RO, and BW but lower the observed Shannon diversity (without coverage standardization) from 8.0–16.2 to 1.9–2.2 in these habitats.

**Figure 6.**
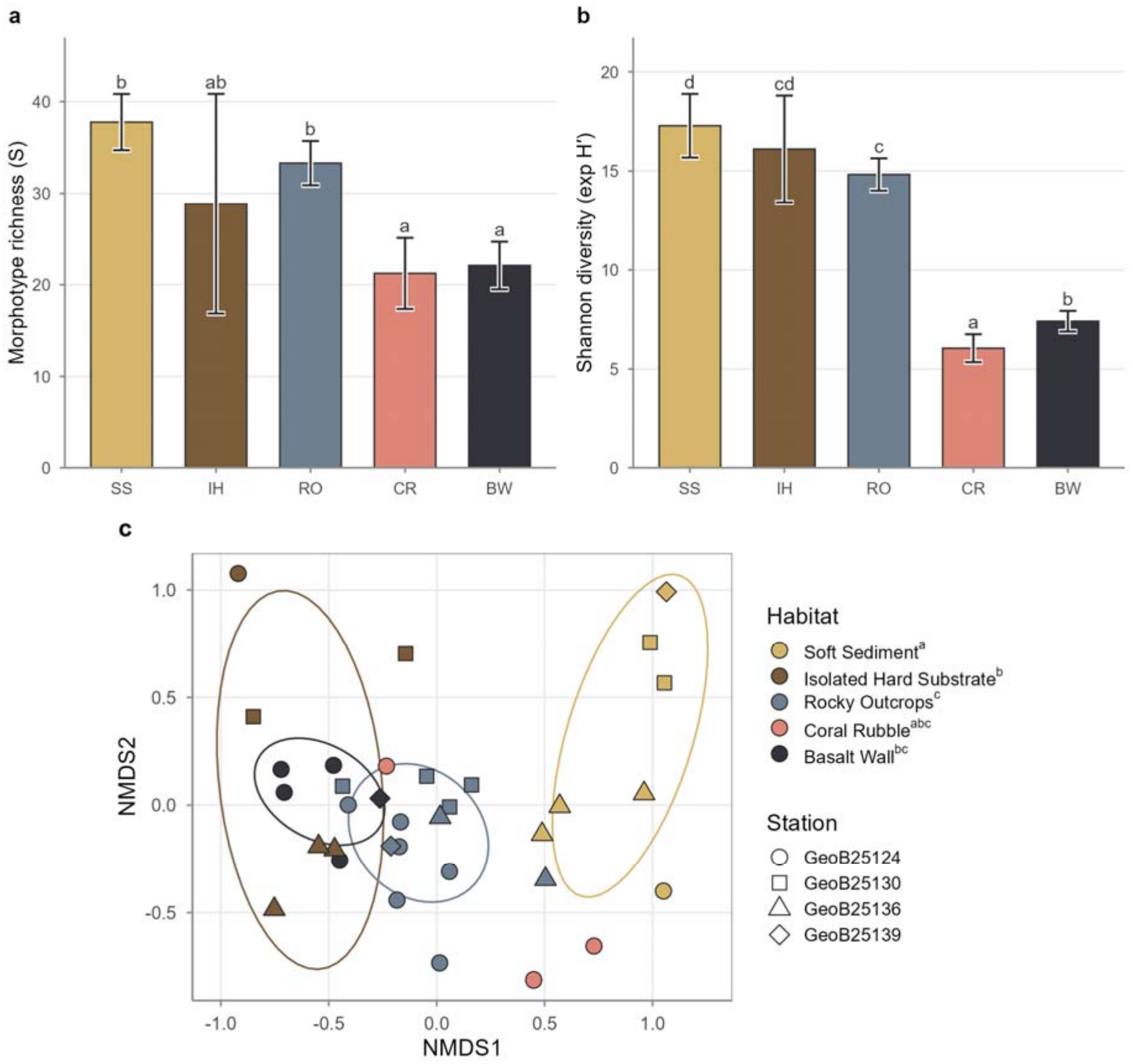
(a) Morphotype richness and (b) Shannon diversity per habitat at equal sample coverage (± 95% CI). (c) nMDS of megafauna composition per segment and habitat (stress = 0.14); ellipses: 1 SD around habitat centroids (not shown for CR with three units). Habitats sharing a superscript letter do not differ significantly in morphotype composition (pairwise ANOSIM, Holm-corrected; R ranges from 0, no separation, to 1, complete separation). With three units, differences between CR and SS, IH, or BW could not reach significance after correction.

### Assemblage composition and differences among stations

Each habitat was characterized by different morphotypes (Table S4). On SS, the stalked glass sponge *Hyalonema* sp. inc. dominated (28% of individuals) and was almost restricted to this habitat (216 of 224 individuals). On RO, ‘yellow’ (23%), Hexactinellida order indet. 1 (17%), and *Tretopleura* sp. inc. (10%) were most abundant. The latter two also characterized IH (together 31% of individuals). Coral rubble was dominated by ‘yellow’ (58%), and BW by ‘yellow’ (31%) and Caryophylliidae gen. indet. (30%), followed by *Psolus* sp. inc. (11%).

Morphotype composition differed among habitats (ANOSIM, n = 34 units with ≥ 15 individuals, R = 0.57, p < 0.001; Table S9). After Holm correction, four of the ten pairs differed significantly (p ≤ 0.013; Table S9): SS differed from RO, IH, and BW, and among the hard substrates only IH differed from RO. Dispersion did not differ significantly among habitats (PERMDISP, p = 0.10). Composition changed in the same sequence as slope and rugosity, from SS via RO to IH and BW (Fig. 6c). Assemblages on SS were the most distinct, with an average dissimilarity of 72–85% to all other habitats. The hard-substrate habitats differed from each other by 56–78%, RO and BW the least, mainly because Caryophylliidae gen. indet., ‘yellow’, and *Psolus* sp. inc. were 14, 4, and 7 times denser on BW. Together, these three morphotypes contributed to 35% of the dissimilarity (SIMPER; Table S10).

Composition also varied among stations, although not in every habitat. Within SS and IH, assemblages differed among stations (ANOSIM, n = 7 units, R = 0.88, p = 0.019 and n = 6 units, R = 0.86, p = 0.017), whereas within RO they did not (n = 13 units, R = 0.18, p = 0.14). On IH, the station effect also held among the 25 boulders with at least three individuals (PERMANOVA, R² = 0.24–0.26, p = 0.002; Fig. S5; Table S11). Boulders of the same station differed more in composition than expected from random draws from a common pool (null model, Bray–Curtis: p = 0.039; Sørensen: p = 0.07), independent of the distance between boulders (Mantel test at GeoB25136, n = 16 boulders, p ≥ 0.60). Larger boulders carried more individuals and morphotypes (n = 38 boulders, p < 0.001), steeper boulders more than their area predicted (p ≤ 0.04). Size explained 11% of the variation in composition (PERMANOVA, p = 0.018), but no more than expected from their higher number of individuals (null model, p = 0.13); slope explained none (p ≥ 0.26). Seven morphotypes were recorded at only one station, six of them in a single unit, but none more often than expected from the distribution of habitats (Table S12).

### Functional composition

Each morphotype was assigned a feeding mode, and sponges also a growth form (Table S13). Suspension feeders made up 97% of all counted individuals (92–100% per habitat), and deposit feeders only 0.4% (Fig. S6; Table S14). Active suspension feeders, almost exclusively sponges, were the largest group in all habitats (57–84% of individuals). Passive suspension feeders, mainly Caryophylliidae gen. indet. and *Psolus* sp. inc., peaked on BW (43%); predators and scavengers, mostly echinasterid sea stars, were most abundant on SS (7%) and CR (5%), with ≤ 3% elsewhere. With the extrapolated abundance of ‘grey’ and ‘white’, active suspension feeders could make up about 99% of individuals on IH, RO, and BW. Feeding-mode composition differed among habitats (ANOSIM, n = 34 units, R = 0.51, p < 0.001). Soft sediment was completely separated from BW (R = 1.00) and also differed from IH and RO, as did RO from BW (Holm-adjusted p ≤ 0.015; Table S15).

Growth-form composition differed among habitats (ANOSIM, n = 33 units, R = 0.34, p < 0.001; Fig. 7; Table S16), but less clearly than morphotype composition (R = 0.57). The main contrast lay between SS and the hard substrates (pairwise ANOSIM, SS vs. RO: R = 0.53, Holm-adjusted p = 0.003). Stalked forms made up 43% of sponges on SS but at most 3% elsewhere, whereas encrusting forms made up 4% on SS and 18–76% on hard substrate (univariate models, both p ≤ 0.001). Together, they accounted for 50–60% of the dissimilarity between SS and RO or BW (SIMPER). Cup- and table-shaped forms dominated on IH (59%) and RO (52%). Among the hard substrates, growth forms differed less than morphotypes, for example between RO and BW (morphotypes R = 0.34; growth forms R = 0.15, p = 0.089). Composition varied most among SS units (PERMDISP, p = 0.025).

**Figure 7.**
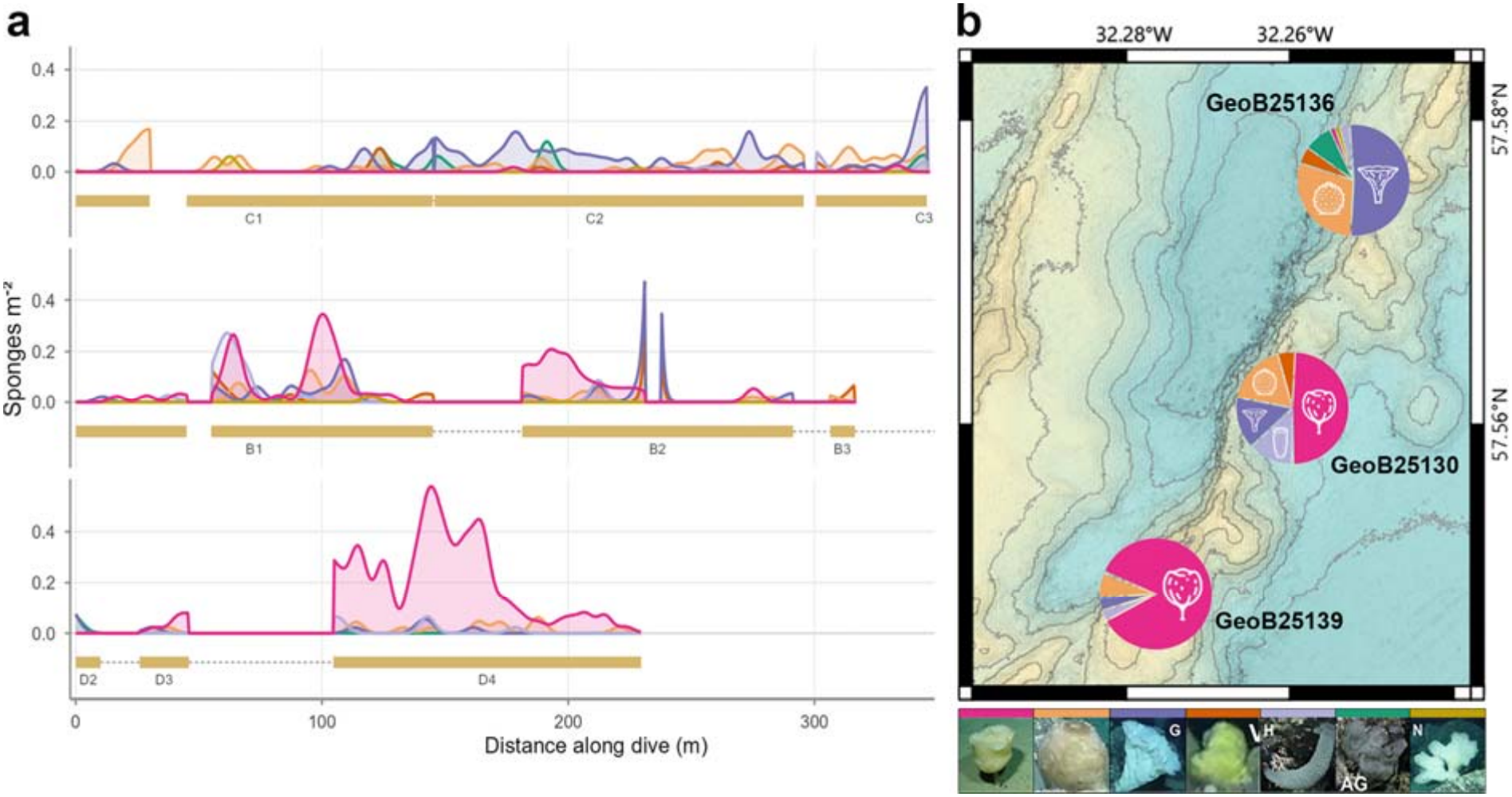
(a) Density of sponges (ind. m^⁻^²) of SS along a part of the dive at GeoB25136 (top, n = 201), GeoB25130 (middle, n = 180), and GeoB25139 (bottom, n = 184). Density is the number of sponges divided by the SS area, both smoothed along the dive with a Gaussian kernel (SD = 3 m). Bars below the curves mark SS in the labeled segments. (b) Growth-form composition of sponges on SS at each station. Photographs show examples of each growth form, with morphotype codes as in Table S4. Colors indicate stalked (magenta), ball/fistular (light orange), cup/table (purple), simple-massive (dark orange), tube/barrel (light purple), encrusting (green), and erect (gold) sponges.

Only SS, RO, and IH occurred at all four stations and could be compared among them. On SS and IH, growth forms differed among stations. Sponge pairs at least 50 m apart at the same station shared their growth form more often than pairs from different stations (SS: 37% vs. 21%; IH: 49% vs. 34%; both p = 0.001). For example, stalked forms made up 85% of SS sponges at GeoB25139, but only 2% at GeoB25136 (Fig. 7). On RO, growth forms were similar at all stations (36% vs. 35%; p = 0.072), although morphotypes varied slightly (16% vs. 13%; p = 0.001). Locally, morphotypes clustered in all three habitats, within 10 m on SS and RO and on the same boulders on IH (all p = 0.001; Table S17). Growth forms clustered clearly only on SS, weakly on RO, and on IH only for encrusting forms (p ≤ 0.009; Table S17). Different morphotypes of the same growth form co-occurred more often than expected only on SS (p = 0.025). On IH, neither growth forms nor morphotypes depended on the distance between boulders (p ≥ 0.07).

## Discussion

Squid Pond and its surrounding abyssal hills are a typical example of a sediment pond setting on a young mid-ocean ridge flank. Tectonic faulting has created steep abyssal hills separated by basement depressions that trap sediment [21]. On these hills, a succession of walls, sediment-covered slopes and terraces repeats over short distances (Fig. 3). Within this mosaic, habitat type rather than water depth structured the megafauna. Hard substrates of all sizes supported dense assemblages of suspension feeders. On SS, in contrast, the fauna was sparse but similarly diverse. Density and composition, however, also varied within habitats. This points to further drivers acting at smaller scales.

Water depth, a proxy for conditions such as pressure and the flux of sinking POC, explained no additional variation in megafaunal density within the sampled range of about 200 m (Table S6). Habitats SS, RO, and IH each occurred across nearly this entire range, whereas BW and CR covered only parts of it. Substrate type therefore appears to be a primary filter within the sampled depth range. Megafaunal density on SS was within the range reported from steep slopes near the Charlie-Gibbs Fracture Zone (CGFZ; 0.07– 0.5 ind. m^⁻^² at four sites) [8], and density on RO slightly exceeded it. Densities on IH and BW were about seven and four times higher, respectively, than the maximum value from the CGFZ. On those slopes, however, neither assemblage composition nor the abundance of major taxa was related to the availability of hard substrate.

Hard substrate is a prerequisite for most sessile fauna, but it does not determine by itself where and how densely they occur. Among the rock habitats IH, RO, and BW, composition differed less than between rock and sediment (Fig. 6c), yet densities on IH and BW (3.33 and 2.11 ind. m^⁻^²; Table S6) far exceeded those on RO (0.65 ind. m^⁻^²). Density and composition also varied within habitats. On RO, densities differed about tenfold among segments, and on SS, assemblages differed among stations. Much of this variation may reflect differences in food supply. Suspension feeders depend on currents to deliver suspended particles, and flow accelerates over elevated and exposed topography. On seamounts, for example, corals are most abundant on peaks and pinnacles, where the flow is accelerated [35]. Boulders (IH) likewise reach into faster flow higher in the benthic boundary layer, which was proposed to favor suspension feeders on larger dropstones [11]. Steeper boulders also carried more individuals and morphotypes than expected from their surface area. At the CGFZ, in contrast, much of the exposed bedrock on one dive lacked megafauna. Keogh et al. [15] hypothesized that the orientation of this terrain relative to the currents reduced the supply of suspended food. Similar differences in exposure may explain the variation among RO segments. Within RO, density also increased with rugosity (Table S18), which at the resolution used here mainly reflects slope and relief. Steeper outcrops may be more exposed to flow and less covered by sediment. Such terrain heterogeneity was suspected to affect the fauna near the CGFZ but could not be quantified there [8].

Feeding modes are consistent with a role for flow. On BW, passive suspension feeders were unusually abundant. Here, one of the highest densities coincided with the lowest Shannon diversity among the counted megafauna. This reflects strong numerical dominance by the colonial stony coral Caryophylliidae gen. indet. and the sea cucumber *Psolus* sp. inc. Both capture food particles with tentacles and depend on ambient flow to deliver them. Sponges, in contrast, can also generate their own feeding current by pumping [36]. Sediment-free surfaces may therefore favor passive suspension feeders where near-bed currents are strong. A similar pattern has been described from other hard substrates that rise above the seafloor. On inactive sulfide features, passive suspension feeders were more abundant on the spires, where the horizontal particle flux is expected to be elevated, than at their base [37]. *Psolus* sp. was also among the five most abundant morphospecies at the CGFZ [15]. This association may thus be common on hard substrates along the MAR. Deposit feeders, however, were nearly absent, even on SS. This is unexpected for two reasons. First, Squid Pond likely acts as a depocenter for sediment from the adjacent slopes [23]. Second, deposit feeders dominated most ROV transects on sedimented terraces of the MAR near the CGFZ [38]. Small deposit feeders, such as elpidiid holothurians [18], are more difficult to detect in oblique ROV video, whereas the CGFZ terraces were surveyed with a downward-facing camera. However, this methodological difference alone is unlikely to explain the near-absence. The surface sediments of Squid Pond also contain little organic carbon (0.23 and 0.38 wt.% in two cores). Such values are typical of ocean-basin sediments away from continental margins (< 0.5 wt.%) [39] and suggest a limited food supply for deposit feeders. Deposit feeders depend on detritus that settles and accumulates on the seafloor. If near-bed flow is strong, little detritus is deposited [19]. Suspension feeders, in contrast, capture particles that the flow carries past them. On the Goban Spur slope, their density and biomass peaked at 1,000–1,500 m, in a highly energetic bottom boundary layer [40]. The dominance of suspension feeders even on SS (92% of individuals) suggests that food arrives mainly in suspension. It may be transported laterally or resuspended by tidal currents and internal waves [6,7].

The dominance of suspension feeders, even on SS, may be related to the interaction between internal waves and the local seafloor topography. The critical slope angle of approximately 7.2° indicates that even relatively gentle seafloor slopes may interact critically with internal waves. This suggests that internal-wave interactions are not restricted to steep abyssal hills but may also occur over more subtle seafloor relief. The importance of internal-wave processes in the region is supported by observations from the Reykjanes Ridge. There, semidiurnal internal-wave energy was particularly high over the ridge crest and varied strongly with the spring–neap tidal cycle [41]. This suggests a substantial and temporally variable energy input available for turbulent dissipation and mixing. Such interactions can enhance near-bottom currents and turbulence through wave breaking. This may promote the resuspension of fine deposited sediment particles and their lateral transport [6]. Internal waves and their energy dissipation due to seafloor morphology may be particularly important for sponge-dominated assemblages in the deep sea. Sponges feed on suspended particulate organic matter, bacteria, and dissolved organic compounds [42], and internal waves enhance the delivery of these resources [7,43]. Resuspended particles may also remain available to other suspension feeders, whereas repeated resuspension and lateral transport may reduce the accumulation of fresh organic material on the seafloor. Consequently, only a fraction of the sinking organic matter may ultimately become available to deposit feeders, potentially limiting their food supply. This mechanism could partly explain the high proportion of suspension feeders observed at Squid Pond, including on SS. However, the proposed link remains hypothetical, as internal-wave activity, near-bottom currents, and suspended particle concentrations were not measured directly at the study site.

If food arrives mainly in suspension, the body form of sessile suspension feeders should also reflect local flow and sedimentation. Sponge growth forms can serve as such environmental proxies [44]. Stalks and basal spicule tufts, common in hexactinellids, anchor sponges in fine sediment. They also raise the filtering body above the sediment–water interface, where the risk of burial and clogging is lower and flow is faster. Encrusting forms resist drag and dislodgement through their low profile and large attachment area. Strong flow keeps their surface free of sediment, whereas sedimentation smothers them [44]. The higher shares of stalked forms on SS and of encrusting forms on hard substrate thus fit a gradient from deposition to exposure. On SS, this deposition presumably concerns mainly fine mineral particles, which can bury and clog sponges, whereas the low organic carbon content suggests that little food accumulates. These relationships, however, were derived for horizontal substrates. On vertical surfaces, crusts escape sedimentation and indicate flow rather than sediment load, and deeper than 200 m they occur mainly on such inclined or vertical surfaces [44], which fits their frequent occurrence on BW. Their scarcity on SS also largely reflects the absence of attachment surfaces rather than flow alone.

Encrusting sponges dominated the megafauna numerically on hard substrate (Fig. 5). Such crusts can contribute substantially to community biomass and function, for example by recycling dissolved organic matter [45]; however, they are easily missed in 2D surveys. On a Caribbean coral reef, encrusting sponges made up 35 ± 18% of reef biomass, but 99.8% of them were missed in top-down surveys [29]. In the deep sea, too, most sponge diversity is thought to lie in small encrusting forms that go unnoticed on video [46]. Their contribution to deep-sea carbon cycling is largely unknown [42], which may partly reflect how easily they are overlooked. Our combination of oblique video and 3D models covers more steep surfaces and avoids planar reference areas, which make densities systematically higher on steep terrain (see Methodological limitations). Even so, deep crevices and surfaces facing away from the camera remain out of view; crust abundance is probably still underestimated.

Growth forms and composition also varied within the same habitat. Assemblage composition on SS varied much more among stations than on RO. On SS, growth-form composition differed strongly among stations, and morphotype composition also changed along dives over a few hundred meters. Stalked forms, for example, made up 85% of sponges on SS at GeoB25139, but only 2% at GeoB25136. Different morphotypes at the same station tended to share a growth form, so stations differed in form beyond their taxonomic composition. This convergence is consistent with differences in near-bed flow and sedimentation among and within stations. Boulders on IH showed the same among-station differences, although they consist of hard substrate. They rise from the flat sediment floor and presumably experience the same near-bed flow as the surrounding sediment, only higher in the boundary layer. On RO, in contrast, growth-form composition differed less among stations, mainly in the share of one encrusting morphotype, and varied mostly within stations, regardless of distance. Exposure on rock may depend mainly on the slope, relief, and orientation of each outcrop, and growth forms may record this less clearly on steep surfaces [44]. As RO spanned the same stations and depths as SS and IH, depth alone is unlikely to explain the differences on flat ground.

Flow and sedimentation, however, do not explain all of the fine-scale structure. On SS, local clustering of growth forms within 10 m was almost entirely due to clustering of single morphotypes. If patches reflected local flow or sedimentation alone, sponges of the same growth form should cluster regardless of morphotype. Similarly, on RO and on single boulders, sponges of the same morphotype occurred together more often than expected, but different morphotypes did not share growth forms more often than expected. Even neighboring boulders, often only about 10 m apart, were not clearly more similar than distant ones. Morphotypes of the same growth form may differ in their requirements, but these patterns also fit recruitment close to established individuals. Sponge larvae are non-feeding, short-lived, and potentially short-dispersing [47], and asexual reproduction by budding appears common in hexactinellids [48]. If larvae settle close to their source, for example because turbulent eddies around rocks retain them [11], the first colonists of a boulder may shape its later assemblage. Properties of single boulders explained little of this pattern. Larger boulders held more individuals and morphotypes, but their composition did not differ beyond what this larger number alone would produce, and slope did not affect composition.

Within the sampled range, the megafauna of Squid Pond therefore appears to be structured by a hierarchy of factors: substrate determines which assemblage can occur, near-bed flow likely modulates its density and composition, and local recruitment shapes single patches and boulders.

## Materials and Methods

### ROV platform, image acquisition and sampling

Exploratory dives were conducted using the ROV MARUM SQUID (Saab Seaeye, UK) during RV Meteor cruise M183 (July–August 2022). The vehicle’s navigation sensor package included a Valeport MiniPS depth sensor, a Tritech PA500 altimeter, a 16CP navigation pod with a 3D magnetometer, and a CDL MiniPOS/NAV3 inertial navigation system (INS) equipped with a ring-laser gyrocompass, integrated with an RDI Workhorse Doppler Velocity Log (DVL). Absolute positions were acquired via the ship-mounted ultra-short baseline (USBL) system Posidonia (iXblue, France). Data from the MiniPOS INS were fused with USBL updates to generate an aided position solution at a higher update rate than provided by the USBL alone [26]. For scale calibration, the ROV was equipped with two parallel lasers spaced 20 ± 0.5 cm apart.

The main pan-and-tilt camera of the ROV was a SULIS Z70 (SULIS Subsea Corporation, England) fitted with a hemispherical dome port and a 12× optical zoom lens. Video footage was recorded in HD at 1920 × 1080 pixels (pix) and 30 frames per second. After acquisition, the video data underwent a rigorous selection process to identify segments suitable for 3D reconstruction. Sequences exhibiting prolonged stationary camera positions, excessive sediment plumes, intervals of sample collection, active camera zooming, or excessive vehicle altitude above the seafloor were excluded. The remaining valid sequences were grouped into consecutive, continuous segments.

In addition to image acquisition, sediment push cores (length 25 cm, inner diameter 8 cm) were taken with the ROV at two sites to sample surface sediments (GeoB25130-6 at 57.559° N, 32.2598° W and GeoB25136-8 at 57.578° N, 32.2502° W) [26]. Upon recovery, the sediment was extruded from the core liners using a piston and sliced at 2 cm intervals. Samples were stored at 4°C prior to carbon analysis.

### Photogrammetric model generation

All 3D models were generated using Agisoft Metashape Professional (v. 2.4.0; hereafter referred to as photogrammetry software) [49]. The 3D reconstruction comprised five main stages: (1) frame extraction and quality filtering, (2) incremental image alignment, (3) iterative tie-point refinement, (4) telemetry integration, and (5) mesh generation. Scaling and scale verification are described in separate sections below. Each segment was processed as an independent chunk, utilizing a dedicated automated camera calibration group.

**(1)** Individual frames were extracted at a rate of one frame per second, ensuring sufficient overlap between consecutive images (typically 60–90%) to facilitate robust photogrammetric alignment. To enhance feature detectability under variable lighting conditions, image contrast was improved using Contrast Limited Adaptive Histogram Equalization (CLAHE) [33]. Following import, an automated quality assessment was performed for each frame. Images with a quality score below 0.5 (dimensionless range: 0– 1) were excluded, adhering to developer recommendations [50].
**(2)** Alignment of the remaining frames was performed sequentially to construct a continuous image chain. This approach mitigates trajectory drift and geometric distortion (commonly referred to as “curling”) inherent in long sequences [33]. The process began by aligning a small batch of approximately 10 frames. Subsequent batches of ∼50 frames were then incrementally aligned and appended to the existing chain. In some instances, the batch size was reduced where geometric distortion (“curling”) was detected, and the alignment was repeated iteratively until a stable geometry was achieved. Alignment was performed at “High” accuracy with a key-point limit of 60,000 and an unlimited tie-point limit.
**(3)** The resulting sparse tie points were cleaned using the Gradual Selection tools. Reconstruction uncertainty, projection accuracy and reprojection error were tightened alternately until a root-mean-square (RMS) reprojection error of ≤ 1.0 pixel was reached. Cameras were optimized after each step, solving for focal length (f), principal-point offsets (cx, cy), radial distortion coefficients (k1–k3) and tangential distortion coefficients (p1, p2). Given the calibrated focal length (∼1,200 pixels) and camera-to-seafloor distances of 0.4– 6 m, an RMS reprojection error of 1 pixel corresponds to a relative model precision of approximately 0.3–5 mm.
**(4)** Following tie-point refinement, ROV navigation data were imported and synchronized to the frame extraction rate to generate a per-frame reference table. Camera positions were derived primarily from the MiniPOS inertial navigation system (integrating USBL fixes from the Posidonia system; iXblue). In instances where MiniPOS data were unavailable, positions were substituted with USBL fixes relayed directly by the ship’s navigation system. Depth values were obtained from the ROV’s pressure sensor. Reference accuracies were constrained to 3 m horizontally and 0.2 m vertically. The horizontal constraint was derived from the specified Posidonia accuracy (0.12% of slant range, CEP50; iXblue, France), corresponding to ∼2 m at a slant range of 1,700 m; this value was conservatively rounded up to account for degraded acoustic conditions reported during the cruise [26]. The vertical constraint was set to twice the ROV’s depth-hold accuracy (10 cm) [26] to accommodate the vertical offset between the pressure sensor and the camera optical center.
**(5)** Dense clouds were generated, and meshes were constructed at “High” quality with “Mild” depth filtering. Artifacts resulting from insufficient exposure or backscatter were manually removed post-generation. Finally, mesh textures were projected as diffuse maps derived from the source imagery.

### Reconstructed area and survey coverage

A total of 22 continuous segments were successfully reconstructed from four ROV stations, utilizing 16,462 aligned images (Table S19). The survey covered a depth range of 1,454 to 1,655 m, with combined segment length extending approximately 2.0 km. The total reconstructed seafloor area at 0.25 m mesh resolution was 11,799 ± 1,770 m², with individual segment areas ranging from 9.7 m² to 1,759 m².

The geometric integrity of the reconstructions was high across all segments. Final root-mean-square (RMS) reprojection errors ranged from 0.60 to 0.91 pixels (median: 0.73 pixels). With median ground sampling distances (GSD) of 1.2–3.0 mm pixel^⁻^¹, this corresponds to a relative model precision of approximately 1.0–2.5 mm.

### Model scaling and uncertainty assessment

Model scaling was primarily constrained by the vehicle navigation data. To validate the scaling accuracy and quantify uncertainty, three complementary approaches were employed, contingent upon data availability:

1. Navigation-Based Uncertainty Estimation: The precision with which navigation data constrained the scale of each segment was quantified using a Monte Carlo simulation. The image-derived camera trajectory was repeatedly fitted to perturbed navigation data over 500 iterations, and the resulting scale uncertainty (σ_s_, 1 SD) was calculated for each segment based on the distribution of scaling factors. Across all 22 segments, these simulations yielded a pooled standard deviation for relative area uncertainty of 15.0%.
2. Laser Scale Verification: In segments where visibility permitted, the known separation of the ROV’s two parallel line lasers (nominal spacing: 0.20 m) served as an independent ground truth. Laser points were identified in the imagery, projected onto the generated mesh, and compared against the nominal spacing to assess local deviations. Measurements were feasible in three segments from two stations; one segment of station GeoB25136 was excluded due to excessive altitude (>4 m) causing inconsistent detection. In the valid segments, measured length deviations ranged from −4.5% to +3.7% (mean signed deviation: −1.6%; scale factor: 0.984), corresponding to a maximum area error of about 9%.
3. Altimeter Consistency Check: ROV altimeter readings were compared with the vertical distance from the camera to the reconstructed mesh surface. To minimize topographic interference, this analysis was restricted to sections over gently sloping (<10°) soft sediment, where relative variations in both metrics should correlate strongly for a correctly scaled model. This comparison across 19 sections (spanning five segments) revealed a mean scale factor of 0.98 (95% CI 0.89–1.08), indicating no statistically significant systematic bias.

### Synthesis of Uncertainty

As neither the laser nor the altimeter checks indicated a consistent systematic bias requiring correction, no post-hoc scale adjustments were applied to the models. Instead, the more conservative uncertainty estimate derived from the navigation-based simulations (±15%) was adopted as a uniform uncertainty bound for all reported segment areas and subsequent habitat and abundance calculations.

### Habitat mapping and classification

To quantify habitat coverage, the mesh regions corresponding to each habitat class were manually delineated directly on the textured models and extracted as separate entities. Subsequently, each extracted mesh was decimated to a target edge length of 0.25 m. This resolution was selected to capture the meso-scale geomorphology of the seafloor while filtering out micro-topographic relief (e.g., small rocks or biogenic structures) inherent in the full-resolution model. Consequently, the area calculated from the decimated mesh represents the habitat surface including broad topographic slopes, rather than the total surface area available for organism attachment. The 0.25 m area is compared with the full-resolution surface area in Table S3.

Surface rugosity, a measure of habitat complexity, was calculated for each unit as the ratio of the full-resolution 3D surface area to that of the mesh decimated to 0.25 m. In addition, the ratio of the surface area of the 0.25 m mesh to its 2D area (horizontal projection) was calculated as the surface/planar ratio (Table S3). Values greater than 1 indicate increasing small-scale structural complexity (rugosity) or increasingly steep terrain (surface/planar ratio).

### Faunal annotation

High-resolution still images were extracted from the ROV video transects of the seafloor that were selected for photogrammetry. As the ROV moved with a speed of approximately 0.1 m s⁻¹, every 20th frame was extracted using the open-source software FFmpeg [51] to avoid overlapping images. A total of 1,417 images were collected, of which 999 images were selected for analyses (Table S19) because they were sufficiently illuminated, not blurred, and did not overlap with a previous image. All frames were loaded into the open-source software “Program for Annotation of Photographs and Rapid Analysis (of Zillions and Zillions) of Images” (PAPARA(ZZ)I) [52].

Almost all megabenthos with > 1 cm size (Fig. S2) that were visible on the images were annotated and identified to the lowest taxonomic level possible (morphotype [mtp]: mostly genus or family level) using published image collections as reference [53]. Two encrusting demosponge morphotypes (‘grey’ and ‘white’) were too small and dense to be counted in all images. They were therefore recorded as present or absent per frame and counted completely in 17 benchmark sections, outlined parts of frames on IH (6), RO (5), and BW (6) with 39.9 m² of visible 3D surface at full mesh resolution (Fig. S3; Table S7).

These sections were chosen based on optimal illumination, image quality, and close proximity of the ROV to the substrate, allowing for the reliable identification of small encrusting taxa. The uncertainty of image-based identifications was reported following the standardization of the open taxonomic nomenclature [54].

Following the annotation, the 2D pixel coordinates of each identified specimen were exported from PAPARA(ZZ)I and imported into the photogrammetry software. Using the corresponding image IDs, virtual markers were placed at the specific pixel coordinates and assigned unique specimen identifiers. The software then calculated the 3D spatial coordinates for each marker by projecting it onto the mesh. This process enabled the georeferencing of each individual, facilitating their assignment to specific habitat types and allowing for detailed 3D distribution analyses.

### Methodological limitations

As the archived ROV footage had not been recorded for photogrammetry, three sources of uncertainty were considered: the reference area for densities, the area uncertainty and unbalanced sampling effort, and observer error in the annotations. Planar (2D) projections underestimate seafloor area on rugose terrain [31,32]. Density estimates on such terrain therefore depend on the choice of reference area. Densities were referenced to the mesh decimated to 0.25 m (see Habitat mapping and classification). To assess the effect of this choice, the area of this reference surface was compared with its 2D projection and with the full-resolution surface (Table S3). Relative to the 2D projection, this reference surface was on average 2% larger on SS and CR, 24–25% larger on RO and IH, and 41% larger on BW (Table S3a). The full-resolution surface was 7% larger than this reference, ranging from 5% on SS to 17% on BW (Table S3b). Densities referenced to the full surface would thus be 4–14% lower. These differences were smaller than the density contrasts among habitats (Table S6).

The area uncertainty of about 15% is not a complete error budget, because it does not include all navigation and photogrammetric errors. Because the footage was recorded for other purposes, sampling effort was also unbalanced among habitats. Isolated hard substrate covered only 112 m², coral rubble occurred at a single station, and growth forms could be compared in only three CR units. Comparisons involving these habitats were therefore treated as preliminary, as noted for exploratory imagery of Arctic seamounts [19]. Manual annotation also introduces observer error. When three annotators independently analyzed the same images, each detected on average only 77% of the specimens, detection ranged from 12% to 100% among morphotypes, and 95% of the specimens detected by all three were classified identically [55]. Absolute densities and morphotype richness are therefore likely underestimated. The separation of similar morphotypes is also less certain than assignments to phyla or feeding modes. Because annotations and habitat classifications were each made by a single observer, such errors should affect all habitats similarly. Comparisons among habitats are therefore less affected than absolute values, although detectability may differ between flat and steep terrain. The analyses therefore focus on relative differences among habitats rather than on absolute densities and richness.

### Sediment geochemistry

Total organic carbon (TOC) content in surface sediments was determined with a combustion elemental analyzer LECO CS744 (LECO Corporation, USA) at the Faculty of Geosciences, University of Bremen. For this analysis, approximately 100 mg of freeze-dried, ground, and homogenized sediment was weighed into a ceramic cup and decalcified with 12.5% HCl to remove inorganic carbon. After drying on a hot plate, the samples were combusted in a stream of oxygen in a high-frequency induction furnace, and the released CO was measured with a non-dispersive infrared detector. Precision was assessed by replicate analyses of four LECO reference standards (0.044–12 wt.% C), yielding relative standard deviations of 0.8–1.7% for standards ≥ 0.99 wt.% C and 5.6% for the lowest standard (0.044 wt.% C).

#### Hydrographic data and critical slope

#### Hydrographic data

Water-column properties were derived from Niskin bottle samples collected with a CTD rosette (SBE 9plus) at four stations in the pond basin (stations M183_15-1, 32-1, 35-1 and 49-1) [34]. As no CTD casts were conducted on the hill flanks, conditions at the dive sites were characterized using samples from the corresponding depth range of the ROV dives (1,454–1,655 m), assuming negligible horizontal gradients over the few-kilometer distance.

#### Critical slope

The critical slope angle α_c_, at which the seafloor slope matches the propagation angle of internal waves, was calculated from the internal-wave dispersion relation:

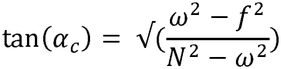

where ω is the wave frequency, f the local Coriolis frequency, and N the buoyancy frequency. At Squid Pond (57.54° N), f = 1.23 × 10^⁻^ s^⁻^¹. A wave period of 6 h (ω = 2.91 × 10^⁻^ s^⁻^¹) and N² = 4.45 × 10^⁻^ s^⁻^² were derived from YoYo-CTD observations in the study area [56].

### Data analysis

#### Sampling units and variables

All analyses were based on segment × habitat units (n = 47), i.e., the seafloor of one habitat within one segment. For each unit, rugosity (ratio of the full-resolution 3D surface area to that of the mesh decimated to 0.25 m) and area-weighted mean slope were determined within the photogrammetry software and are reported as mean ± standard deviation (SD) across the units of a habitat, as is the share of unit area steeper than 45°. The coverage area was derived from the 3D models at 0.25 m mesh resolution, and densities were calculated as individuals per m² of coverage (ind. m⁻²). The total reconstructed area is reported with its relative uncertainty of ±15% (see Model scaling and uncertainty assessment), and habitat cover as percentage of the reconstructed area. The pooled density (individuals per total section area) of ‘grey’ and ‘white’ was converted to the 0.25 m surface with the habitat-specific ratio of full to 0.25 m surface area (Table S3b).

Morphotypes were assigned to a feeding mode following the FUN Azores trait database [57], the literature and video observations, with a certainty score from 0 to 3. Sponge morphotypes were additionally assigned to seven growth forms [44]. Growth-form composition was expressed as the share of counted sponges per unit (units with ≥ 10 sponges, n = 33). In the text, shares of taxa and feeding modes are given as percentage of individuals, and shares of growth forms as percentage of sponges, pooled per habitat, per station or over all habitats; ranges across habitats are given as minimum–maximum.

#### Univariate models

Counts and shares were analyzed with generalized linear mixed models (GLMMs). Differences among habitats were tested with a negative binomial GLM with log section area as offset (likelihood-ratio test), and 95% confidence intervals were obtained by resampling the sections within each habitat (10,000 bootstrap draws). Individual counts per unit were modeled with a negative binomial distribution (log link), log unit area as offset and segment nested within station as random effects. Fixed effects were habitat, rugosity (log-transformed) or slope, each together with centered water depth. Rugosity and slope (both standardized) were fitted in separate models because of their collinearity, and rugosity was also added to the habitat model. Terms were tested by likelihood-ratio tests (reported with n, χ², degrees of freedom (df) and p value), and models were compared by AIC. Habitats were compared post hoc by Tukey-adjusted contrasts of estimated marginal means. Habitat densities are reported as these estimated marginal means, back-transformed to ind. m⁻², with 95% confidence intervals (CI). Effects of rugosity and slope were also tested separately within SS and RO, with station as random effect. Residuals were checked with simulation-based diagnostics. Growth-form shares were modeled with a beta-binomial distribution, habitat as fixed effect and station as random effect. When random effect or overdispersion could not be estimated, the random effect was dropped or a binomial distribution was used.

#### Diversity

Morphotype diversity per habitat was estimated as Hill numbers of order q = 0 and q = 1 [58] by coverage-based rarefaction and extrapolation (up to twice the largest sample) and compared at the lowest observed coverage (96%), with 95% confidence intervals from 200 bootstrap replicates [59]. Richness (q = 0) and Shannon diversity (q = 1) are reported as effective numbers of morphotypes at this coverage with 95% CI. Sampling completeness was estimated as observed relative to Chao1-estimated richness [60] and is reported as percentage of morphotypes recorded.

#### Multivariate analyses

Three matrices were analyzed: square-root transformed densities of morphotypes and of trait modalities (units with ≥ 15 individuals, n = 34), and untransformed growth-form shares (n = 33). Bray–Curtis dissimilarities were used throughout. Differences among habitats were tested by analysis of similarities (ANOSIM; 9,999 permutations restricted within stations) [61], followed by pairwise ANOSIM with Holm-adjusted p values [62] and the minimum attainable p value for each pair. ANOSIM results are reported with n, the R statistic (from 0, no separation, to 1, complete separation) and p value. Differences among stations were tested within SS, IH, and RO, the habitats sampled at three or four stations, and for growth forms by permutations restricted within habitats. Multivariate dispersion was compared by permutational analysis of multivariate dispersions (PERMDISP) [63], and the morphotypes, trait modalities or growth forms contributing most to similarity within and dissimilarity between habitats were identified by similarity percentages (SIMPER) (70% cumulative contribution) [61]; average Bray–Curtis dissimilarities and contributions to them are given in percent. Morphotype composition was visualized by non-metric multidimensional scaling (nMDS; two dimensions, up to 200 random starts). For morphotypes recorded at only one station, the probability that all occupied units fell within a single station was calculated, assuming equal densities within habitats at all stations. The expected share of each station was derived from its share of the area of the habitats occupied by the morphotype, and p values were adjusted for the false discovery rate [64].

## Spatial structure

The spatial distribution of sponges on SS, RO, and IH was analyzed from the 3D positions of all located individuals (SS: n = 589; RO: n = 1,894; IH: n = 143); ‘grey’ and ‘white’ were not included. Sponges were paired and it was recorded whether both had the same growth form or morphotype. The proportion of such pairs was compared among 3D distance classes within stations (mark connection function; SS and RO: 0–5, 5–10, 10–25, 25–50, 50–100, 100–250, and > 250 m; IH, between boulders: 0–10, 10–25, 25–50, 50–100, and > 100 m) and with pairs from different stations. Expected proportions were obtained by random labeling: positions were kept fixed and labels were permuted within stations (999 permutations). Local clustering was tested for pairs < 10 m apart on SS and RO and for pairs on the same boulder on IH, and for each label with ≥ 15 sponges (Holm-adjusted). On IH, near (< 25 m) and distant boulders of the same station were also compared, with boulder positions permuted within stations. Differences among stations were tested by comparing pairs ≥ 50 m apart at the same station with pairs from different stations, with labels permuted across all sponges of a habitat. To distinguish clustering of growth forms from clustering of single morphotypes, local and station tests were repeated for pairs of different morphotypes only. All tests were one-sided. Results are given as the percentage of pairs sharing a label (e.g., pairs at the same station vs. pairs from different stations) with the permutation p value; with 999 permutations, the smallest attainable p value is 0.001. Variation among and within stations was further partitioned using local units (25 × 25 m grid cells with ≥ 5 sponges on SS and RO; boulders with ≥ 3 sponges on IH): PERMANOVA on Bray–Curtis dissimilarities of label shares with station as factor (reported as R² and p value), the Spearman correlation between dissimilarity and log10 distance of units within stations (unit positions permuted within stations), and binomial GLMMs for each frequent label with random effects for station and local unit (Table S17).

## Software

All analyses were carried out in R (v. 4.6.1) [65] using glmmTMB for GLMMs [66], emmeans for post hoc comparisons [67], DHARMa for residual diagnostics [68], iNEXT for Hill numbers [59] and vegan for ANOSIM, SIMPER, PERMDISP, nMDS and Chao1 [69]; figures were produced with ggplot2 [70] and patchwork [71]. Estimates are given with 95% confidence intervals. Exact p values are given down to p < 0.001; where several tests are summarized, the largest (p ≤) or smallest (p ≥) p value is given, and p < 0.05 was considered significant.

## Acknowledgements

We thank Captain Rainer Hammacher and the crew of RV Meteor, as well as the ROV MARUM SQUID team (N. Nowald, S. Schillai, S. Klar and V. Vittori), for their support during expedition M183. We are grateful to Wolfgang Bach, chief scientist of M183, for providing access to the ROV video footage and navigation data. We would also like to thank Yann Marcon (Seafloor Exploration Group, MARUM, University of Bremen) for his advice on Metashape processing. TOC data for push cores GeoB25130-6 and GeoB25136-8 were provided by Sabine Kasten (AWI Bremerhaven) and were analyzed for TOC by Brit Kockisch (Sedimentology Group, Faculty of Geosciences, University of Bremen).

## AI Declaration

During the preparation of this work, the authors used Claude Opus 5.5 [72] to help structure and debug the R code for the statistical analyses. Claude and DeepL [73] were used to revise parts of the manuscript text and to improve language and readability. All results of these tools were reviewed and revised by the authors. The Nano Banana 2 image model in Gemini [74] was used to generate initial drafts of the pictograms in Fig. 7 from the original ROV images. These drafts were then edited manually in Adobe Photoshop (v. 28.0.1) [75]. The authors take full responsibility for the content of this article.

## Author contributions

P.B. and T.S. conceived the study. P.B. performed the photogrammetric 3D reconstructions, classified the habitats, carried out the ecological analyses and wrote the first draft of the manuscript. T.S. annotated and identified the megabenthic fauna in the seafloor images and supervised the study. C.N. processed and analyzed the geological data and wrote the sections on the geological setting. U.H. analyzed the CTD data, calculated the critical slope and wrote the corresponding sections. All authors revised and approved the final manuscript.

## Additional information

The authors declare no competing interests.

## References

1. Ramirez-Llodra, E. et al. Deep, diverse and definitely different: unique attributes of the world’s largest ecosystem. Biogeosciences 7, 2851–2899 (2010).

2. Allcock, A. L. et al. Deep-sea ecosystems of the North Atlantic Ocean: discovery, status, function and future challenges. Deep Sea Res. Part I 226, 104580 (2025).

3. Puerta, P. et al. Influence of water masses on the biodiversity and biogeography of deep-sea benthic ecosystems in the North Atlantic. Front. Mar. Sci. 7, 239 (2020).

4. Priede, I. G. et al. Drivers of biomass and biodiversity of non-chemosynthetic benthic fauna of the Mid-Atlantic Ridge in the North Atlantic. Front. Mar. Sci. 9, 866654 (2022).

5. Martin, J. H., Knauer, G. A., Karl, D. M. & Broenkow, W. W. VERTEX: carbon cycling in the northeast Pacific. Deep Sea Res. Part A 34, 267–285 (1987).

6. van Haren, H., Hanz, U., de Stigter, H., Mienis, F. & Duineveld, G. Internal wave turbulence at a biologically rich Mid-Atlantic seamount. PLOS ONE 12, e0189720 (2017).

7. Hanz, U. et al. Long-term observations reveal environmental conditions and food supply mechanisms at an Arctic deep-sea sponge ground. J. Geophys. Res. Oceans 126, e2020JC016776 (2021).

8. Bell, J. B., Alt, C. H. S. & Jones, D. O. B. Benthic megafauna on steep slopes at the Northern Mid-Atlantic Ridge. Mar. Ecol. 37, 1290–1302 (2016).

9. Roberts, J. M., Wheeler, A. J. & Freiwald, A. Reefs of the deep: the biology and geology of cold-water coral ecosystems. Science 312, 543–547 (2006).

10. Maldonado, M. et al. Sponge grounds as key marine habitats: a synthetic review of types, structure, functional roles, and conservation concerns. in Marine Animal Forests (eds Rossi, S., Bramanti, L., Gori, A. & Orejas, C.) 145–183 (Springer, 2017).

11. Meyer, K. S. et al. Rocky islands in a sea of mud: biotic and abiotic factors structuring deep-sea dropstone communities. Mar. Ecol. Prog. Ser. 556, 45–57 (2016).

12. Stratmann, T., Murillo, F. J., Sacau, M., Alonso, M. K. & Kenchington, E. Role of Astrophorina sponges (Demospongiae) in food-web interactions at the Flemish Cap (NW Atlantic). Mar. Ecol. Prog. Ser. 729, 99–116 (2024).

13. FAO. International Guidelines for the Management of Deep-Sea Fisheries in the High Sea*s* (Food and Agriculture Organization of the United Nations, 2009).

14. Hareide, N.-R. & Garnes, G. The distribution and catch rates of deep water fish along the Mid-Atlantic Ridge from 43 to 61°N. Fish. Res. 51, 297–310 (2001).

15. Keogh, P., Command, R. J., Edinger, E., Georgiopoulou, A. & Robert, K. Benthic megafaunal biodiversity of the Charlie-Gibbs fracture zone: spatial variation, potential drivers, and conservation status. Mar. Biodivers. 52, 55 (2022).

16. Mortensen, P. B., Buhl-Mortensen, L., Gebruk, A. V. & Krylova, E. M. Occurrence of deep-water corals on the Mid-Atlantic Ridge based on MAR-ECO data. Deep Sea Res. Part II 55, 142–152 (2008).

17. Watanabe, S., Metaxas, A., Sameoto, J. & Lawton, P. Patterns in abundance and size of two deep-water gorgonian octocorals, in relation to depth and substrate features off Nova Scotia. Deep Sea Res. Part I 56, 2235–2248 (2009).

18. Alt, C. H. S. et al. Trawled megafaunal invertebrate assemblages from bathyal depth of the Mid-Atlantic Ridge (48°–54°N). Deep Sea Res. Part II 98, 326–340 (2013).

19. Stratmann, T. et al. Habitat types and megabenthos composition from three sponge-dominated high-Arctic seamounts. Sci. Rep. 12, 20610 (2022).

20. Talwani, M., Windisch, C. C. & Langseth, M. G. Reykjanes Ridge crest: a detailed geophysical study. J. Geophys. Res. 76, 473–517 (1971).

21. Martinez, F. & Hey, R. Propagating buoyant mantle upwelling on the Reykjanes Ridge. Earth Planet. Sci. Lett. 457, 10–22 (2017).

22. Lackschewitz, K. S., Endler, R., Gehrke, B., Wallrabe-Adams, H. A. & Thiede, J. Evidence for topography- and current-controlled deposition on the Reykjanes Ridge between 59°N and 60°N. Deep Sea Res. Part I 43, 1683–1711 (1996).

23. van Andel, T. H. & Komar, P. D. Ponded sediments of the Mid-Atlantic Ridge between 22° and 23° north latitude. Geol. Soc. Am. Bull. 80, 1163–1190 (1969).

24. Daniault, N. et al. The northern North Atlantic Ocean mean circulation in the early 21st century. Prog. Oceanogr. 146, 142–158 (2016).

25. Seton, M. et al. A global data set of present-day oceanic crustal age and seafloor spreading parameters. Geochem. Geophys. Geosyst. 21, e2020GC009214 (2020).

26. Bach, W. et al. *Initiation of a Ridge Flank Observatory off the Southern Reykjanes Ridge – Part 1: Site Survey, RIFLOR_1, Cruise No. M183, July 13 – August 09*, *2022, Ponta Delgada (Portugal) – St. John’s (Canada)*. METEOR-Berichte M183 10.48433/cr_m183 (2022).

27. GEBCO Compilation Group. GEBCO 2024 Grid 10.5285/1c44ce99-0a0d-5f4f-e063-7086abc0ea0f (2024).

28. QGIS Development Team. QGIS Geographic Information System (version 4.4.0) https://www.qgis.org (2026).

29. Kornder, N. A. et al. Implications of 2D versus 3D surveys to measure the abundance and composition of benthic coral reef communities. Coral Reefs 40, 1137–1153 (2021).

30. Robert, K., Jones, D. O. B., Georgiopoulou, A. & Huvenne, V. A. I. Cold-water coral assemblages on vertical walls from the Northeast Atlantic. Divers. Distrib. 26, 284–298 (2020).

31. Robert, K. et al. New approaches to high-resolution mapping of marine vertical structures. Sci. Rep. 7, 9005 (2017).

32. Price, D. M. et al. Using 3D photogrammetry from ROV video to quantify cold-water coral reef structural complexity and investigate its influence on biodiversity and community assemblage. Coral Reefs 38, 1007–1021 (2019).

33. Flores, C. H. & ten Brink, U. S. Photogrammetry of the deep seafloor from archived unmanned submersible exploration dives. J. Mar. Sci. Eng. 12, 1250 (2024).

34. Esposito, M., Bach, W., Röhler, A. & Achterberg, E. P. Physical oceanography from (deep) towed CTD during METEOR cruise M183. PANGAEA 10.1594/PANGAEA.964072 (2023).

35. Genin, A., Dayton, P. K., Lonsdale, P. F. & Spiess, F. N. Corals on seamount peaks provide evidence of current acceleration over deep-sea topography. Nature 322, 59–61 (1986).

36. Riisgård, H. U. & Larsen, P. S. Particle capture mechanisms in suspension-feeding invertebrates. Mar. Ecol. Prog. Ser. 418, 255–293 (2010).

37. Meneses, M. J. et al. Vertical distributions of megafauna on inactive vent sulfide features correspond to their feeding modes. Mar. Environ. Res. 200, 106649 (2024).

38. Alt, C. H. S., Kremenetskaia, A., Gebruk, A. V., Gooday, A. J. & Jones, D. O. B. Bathyal benthic megafauna from the Mid-Atlantic Ridge in the region of the Charlie-Gibbs fracture zone based on remotely operated vehicle observations. Deep Sea Res. Part I 145, 1–12 (2019).

39. Seiter, K., Hensen, C., Schröter, J. & Zabel, M. Organic carbon content in surface sediments—defining regional provinces. Deep Sea Res. Part I 51, 2001–2026 (2004).

40. Flach, E., Lavaleye, M., de Stigter, H. & Thomsen, L. Feeding types of the benthic community and particle transport across the slope of the N.W. European continental margin (Goban Spur). Prog. Oceanogr. 42, 209–231 (1998).

41. Vic, C., Ferron, B., Thierry, V., Mercier, H. & Lherminier, P. Tidal and near-inertial internal waves over the Reykjanes Ridge. J. Phys. Oceanogr. 51, 419–437 (2021).

42. Bart, M. C., Hudspith, M., Rapp, H. T., Verdonschot, P. F. M. & de Goeij, J. M. A deep-sea sponge loop? Sponges transfer dissolved and particulate organic carbon and nitrogen to associated fauna. Front. Mar. Sci. 8, 604879 (2021).

43. Davison, J. J., van Haren, H., Hosegood, P., Piechaud, N. & Howell, K. L. The distribution of deep-sea sponge aggregations (Porifera) in relation to oceanographic processes in the Faroe-Shetland Channel. Deep Sea Res. Part I 146, 55–61 (2019).

44. Schönberg, C. H. L. No taxonomy needed: sponge functional morphologies inform about environmental conditions. Ecol. Indic. 129, 107806 (2021).

45. Rix, L. et al. Coral mucus fuels the sponge loop in warm- and cold-water coral reef ecosystems. Sci. Rep. 6, 18715 (2016).

46. OSPAR Commission. Background Document for Deep-Sea Sponge Aggregations. Biodiversity Series, Publication No. 485/2010 (OSPAR Commission, 2010).

47. Mariani, S., Uriz, M.-J., Turon, X. & Alcoverro, T. Dispersal strategies in sponge larvae: integrating the life history of larvae and the hydrologic component. Oecologia 149, 174–184 (2006).

48. Teixidó, N., Gili, J.-M., Uriz, M.-J., Gutt, J. & Arntz, W. E. Observations of asexual reproductive strategies in Antarctic hexactinellid sponges from ROV video records. Deep Sea Res. Part II 53, 972–984 (2006).

49. Agisoft LLC. Agisoft Metashape Professional (version 2.4.0) https://www.agisoft.com (2025).

50. Agisoft LLC. Agisoft Metashape User Manual: Professional Edition https://www.agisoft.com/downloads/user-manuals/ (2024).

51. FFmpeg Developers. FFmpeg (version 9.1) https://ffmpeg.org (2026).

52. Marcon, Y. & Purser, A. PAPARA(ZZ)I - Program for Annotation of Photographs and Rapid Analysis (of Zillions and Zillions) of Images (2022).

53. Alt, C. H. S. On the benthic invertebrate megafauna at the Mid-Atlantic Ridge, in the vicinity of the Charlie-Gibbs Fracture Zone. PhD thesis, Univ. Southampton (2012).

54. Horton, T. et al. Recommendations for the standardisation of open taxonomic nomenclature for image-based identifications. Front. Mar. Sci. 8, 620702 (2021).

55. Durden, J. M. et al. Comparison of image annotation data generated by multiple investigators for benthic ecology. Mar. Ecol. Prog. Ser. 552, 61–70 (2016).

56. Esposito, M., Bach, W., Röhler, A. & Achterberg, E. P. Physical oceanography of a 24 hours vertical yo-yo CTD cast during METEOR cruise M183. PANGAEA 10.1594/PANGAEA.964076 (2023).

57. Campanyà-Llovet, N. et al. FUN Azores: a FUNctional trait database for the meio-, macro-, and megafauna from the Azores Marine Park (Mid-Atlantic Ridge). Front. Ecol. Evol. 11, 1050268 (2023).

58. Chao, A. et al. Rarefaction and extrapolation with Hill numbers: a framework for sampling and estimation in species diversity studies. Ecol. Monogr. 84, 45–67 (2014).

59. Hsieh, T. C., Ma, K. H. & Chao, A. iNEXT: an R package for rarefaction and extrapolation of species diversity (Hill numbers). Methods Ecol. Evol. 7, 1451–1456 (2016).

60. Chao, A. Nonparametric estimation of the number of classes in a population. Scand. J. Stat. 11, 265–270 (1984).

61. Clarke, K. R. Non-parametric multivariate analyses of changes in community structure. Aust. J. Ecol. 18, 117–143 (1993).

62. Holm, S. A simple sequentially rejective multiple test procedure. Scand. J. Stat. 6, 65–70 (1979).

63. Anderson, M. J. Distance-based tests for homogeneity of multivariate dispersions. Biometrics 62, 245–253 (2006).

64. Benjamini, Y. & Hochberg, Y. Controlling the false discovery rate: a practical and powerful approach to multiple testing. J. R. Stat. Soc. Ser. B Methodol. 57, 289–300 (1995).

65. R Core Team. R: A Language and Environment for Statistical Computing. R Foundation for Statistical Computing https://www.R-project.org (2026).

66. Brooks, M. E. et al. glmmTMB balances speed and flexibility among packages for zero-inflated generalized linear mixed modeling. R J. 9, 378–400 (2017).

67. Lenth, R. V., et al. emmeans: Estimated Marginal Means, aka Least-Squares Means. R package version 2.0.5 https://CRAN.R-project.org/package=emmeans (2026).

68. Hartig, F. DHARMa: residual diagnostics for hierarchical (multi-level/mixed) regression models. R package version 0.5.1 https://CRAN.R-project.org/package=DHARMa (2026).

69. Oksanen, J. et al. vegan: Community Ecology Package. R package version 2.7-8 https://CRAN.R-project.org/package=vegan (2026).

70. Wickham, H. ggplot2: Elegant Graphics for Data Analysis (Springer, 2016).

71. Pedersen, T. L. patchwork: The Composer of Plots. R package version 1.3.2 https://CRAN.R-project.org/package=patchwork (2025).

72. Anthropic. Claude https://claude.ai (2026).

73. DeepL SE. DeepL Translator https://www.deepl.com/translator (2026).

74. Google. Gemini https://gemini.google.com (2026).

75. Adobe Inc. Adobe Photoshop https://www.adobe.com/products/photoshop.html (2026).

